# A Split GFP Rheostat reveals the effect of codon order on protein yield and expression burden

**DOI:** 10.64898/2026.12.23.776446

**Authors:** Maud Hofmann, Alexandra Loudieres, Rafael Montenegro-Marín, Joshua Ricouvier, Matthias Függer, Olivier Borkowski, Thomas Nowak, Manish Kushwaha

**Author notes:** London Biofoundry, Department of Infectious Disease, Faculty of Medicine, Imperial College London, London, UK.

## Abstract

Efficient translation is essential for protein production, and in turn for engineering genetic circuits and metabolic pathways. Its output is set mainly at initiation, the focus of most engineering approaches. Few studies have harnessed elongation to tune expression, and fewer still have asked whether codon order, rather than identity, shapes output. The question has remained open because the amino acid sequence of a protein constrains design to synonymous codon choice, leaving codon order fixed. Here we lift this constraint with the novel Split GFP Rheostat (SGR), in which split inteins flanking any coding insert reconstitute superfolder GFP, so that the insert’s effect on yield and growth can be measured. Very high initiation rates reduced yield in *Escherichia coli* and cell-free expression, with growth recovery in the former, indicating that translation had become elongation-limited. Operating in this regime makes the SGR sensitive to codon order. At identical codon composition, multiple codon ramps outperformed one, increasing yield up to 63-fold in cells and 76-fold in cell-free. A totally asymmetric simple exclusion process model reproduced these trends in both settings. These results establish codon order, not merely composition, as a key determinant of protein yield and expression burden. Because it accepts any coding sequence, the SGR can guide codon design for proteins with no natural counterparts, including those from generative AI models.

## Introduction

Heterologous protein expression is central to many biotechnological processes and synthetic biology applications, from cellular bio-factories to sense-and-respond genetic circuits ^1,2^. Such expression sequesters shared cellular resources and reduces fitness, which through host-circuit feedback reduces expression itself ^3,4^. Translation dominates this burden, consuming as estimated ~96% of the ATP spent on an average gene ^5^. An overexpressed unnecessary protein fraction displaces the translational and metabolic fraction, thus slowing growth ^6,7^. Across generations, selective pressure enriches variants that silence or delete the burdensome construct ^8,9^.

Protein expression can be tuned at translation initiation, through ribosome binding site (RBS) engineering ^10^, and at elongation, through codon choice ^11,12^, their interplay setting the steady-state output ^13,14^. Most natural genes are initiation-limited ^15,16^ or carry an N-terminal codon ramp ^17^, features that prevent elongating ribosomes from overcrowding the transcript. Elongation becomes limiting only at the high initiation rates of synthetic constructs ^18^, where increased RBS strength yields a plateau rather than more protein ^19^, or under amino-acid starvation ^15^. Classical algorithms nonetheless maximise codon adaptation ^20,21^, which can depress yield ^12,22^. More recent tools harmonise local codon optimisation to match the native host ^23^, or implement natural-like codon context ^24^. Despite these advances, most codon optimisation strategies primarily focus on codon composition, local codon preferences, or predicted tRNA availability. They do not explicitly account for the spatial organisation of elongation bottlenecks and their impact on ribosomal traffic, or on the consequent expression burden.

Burden has been measured by expressing proteins of interest in cells and cell-free expression systems ^3,25^, but never linked to an arbitrary coding sequence, a gap that is likely to widen as generative AI models design *de novo* proteins with no natural codon order to emulate ^26^, tuneable only by synonymous substitution ^27,28^. No validated method currently exists to analyse how arbitrary coding-sequence codon composition and order determine protein expression level and its associated growth cost. Here, we have built the Split GFP Rheostat (SGR) system, which measures the expression and growth cost of any in-frame coding sequence. We find that expression falls with insert length and decreasing codon optimisation. Redistributing an identical codon composition into multiple ramps instead of a single one raises expression by up to 63-fold, an effect that global codon metrics, such as Codon Frequency (CF) ^29^, Codon Adaptation Index (CAI) ^30^ or tRNA Adaptation Index (tAI) ^31^, cannot capture. *In vitro* cell-free expression reproduces the *in vivo* insert-specific expression levels, with multi-ramp design expressing up to 76-fold more than single ramp design. A TASEP model captures the codon-order behaviour and predicts ribosomal flux across constructs *in vivo* and *in vitro*, attributing the expression gain in multi-ramp sequences to ribosomal queue architecture: one long traffic jam in a single ramp sequence is replaced by several short ones in a multi-ramp one.

## Results

### Split GFP Rheostat reports sequence-specific impact on translation elongation

The novel SGR tool built in this work consists of a superfolder GFP (sfGFP) split between β-sheets 1 and 2, with the intein sequences NpuN and SspC at the split site ^32,33^. Between the inteins, and flanked by two flexible GS-linkers, a 21 nt Golden Gate adapter site (GG_7aa_) accepts any arbitrary coding sequence as insert. SGR expression is under the control of a constitutive consensus promoter (J23119 ^34^), and a strong ribosome binding site (RBS) with translation initiation rate (TIR) of ~95,000 a.u. on the RBS Calculator v2.1 scale ^35^ (Fig. 1a). The insertion site is placed 137 aa downstream of the start codon because an N-terminal insert can influence translation initiation, confounding initiation with elongation effects ^10,18,36^, and a C-terminal insert need not be completely translated for fluorescence to be observed. Upon translation, the inteins interact to reconstitute the two GFP halves into a fluorescent sfGFP β-barrel, giving an insert-specific readout of protein expression level (Fig. 1a).

**Figure 1.**
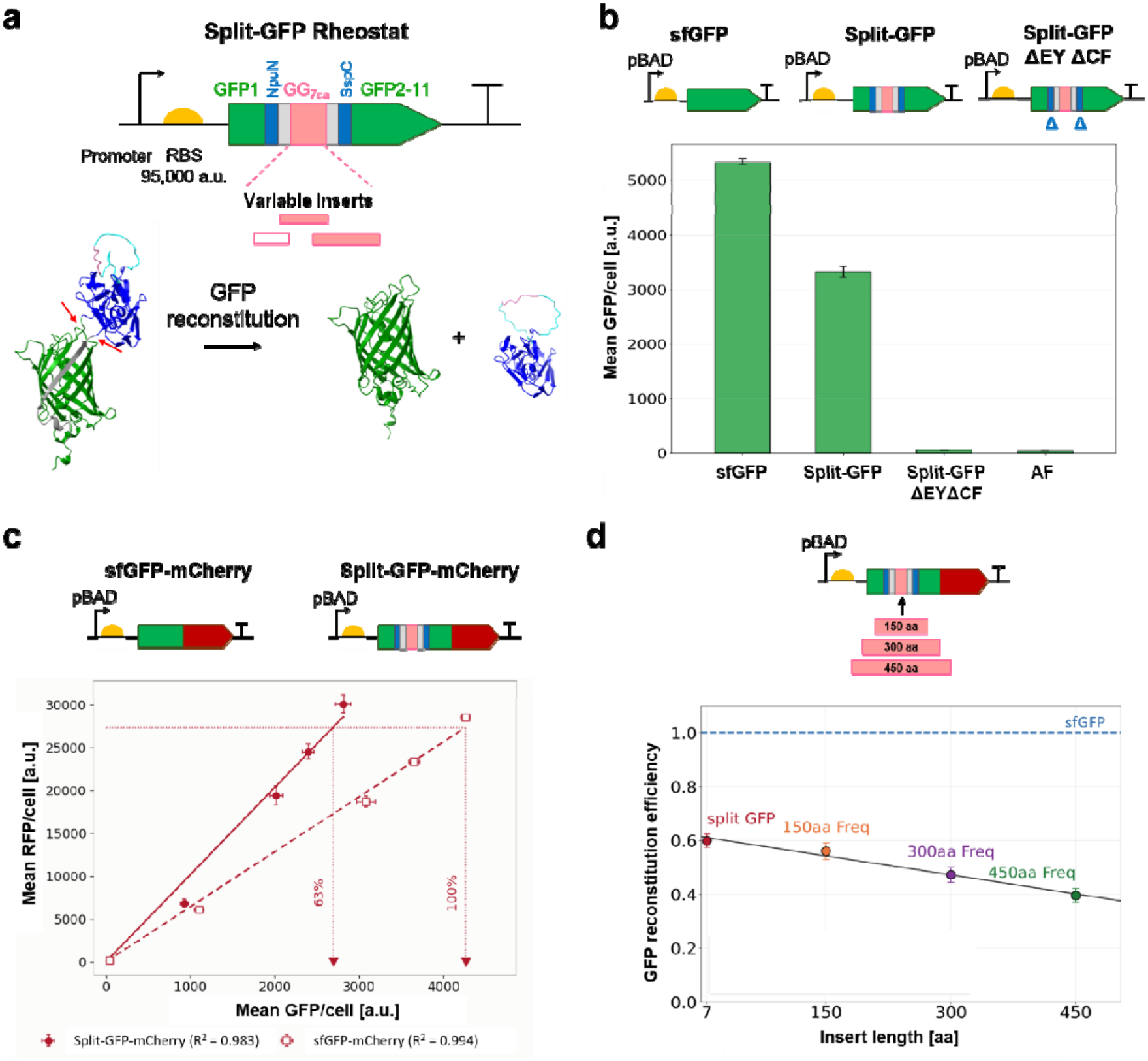
GFP reconstitution in the Split GFP Rheostat depends on intein interaction. **(a)** The Split GFP Rheostat (SGR) consists of an sfGFP gene (green) split between β-sheets 1 and 2, with the split site carrying the inteins NpuN and SspC (blue), flexible linkers (grey) and a 21 nt Golden Gate (GG) adapter (pink) into which any arbitrary protein-coding sequence can be cloned. Once the whole coding sequence has been translated, the inteins interact to bring the two GFP halves together to reconstitute a β-barrel that fluoresces. The costlier the insert is to translate, the lower the fluorescence output. **(b)** Schematics and flow cytometry measurements of the constructs used to test the dependence of fluorescence on intein function: sfGFP (with no intein or insert), Split-GFP (sfGFP with NpuN/SspC inteins and the 21 nt/7 aa GG adapter used for insert cloning), Split-GFP ΔEYΔCF (like Split-GFP, but with the ΔEY deletion in the N-extein and the ΔCF deletion in the C-extein) and AF, an autofluorescence control carrying the empty pSEVA191 vector backbone. **(c)** sfGFP and Split-GFP, each fused to a C-terminus mCherry and under the control of the pBAD promoter. mCherry is plotted against sfGFP for a range of induction levels, both measured by flow cytometry. At the same mCherry level, the GFP level reports the efficiency of barrel reconstitution for the same amount of full-length translation product. Medians of the green (BL1-H) and red (YL2-H) fluorescence distributions measured by flow cytometry are reported as the fluorescence of each replicate. **(d)** GFP reconstitution efficiencies of Split-GFP constructs carrying the 7 aa GG adapter or increasing lengths (150 aa, 300 aa and 450 aa) of a fully disordered protein (FrequencyClock protein, DP04280), plotted against insert length. Reconstitution efficiency is calculated as in (c). Data in (b)-(d) are means ± s.d.; n = 3.

The inteins and GG_7aa_ impose an expression cost of their own, reducing fluorescence relative to sfGFP by 38% in vivo (Fig. 1b) and by 25% in an *in vitro* cell-free expression system (*Methods, Supplementary Info*), consistent with their extra 170 aa in a total protein length of 408 aa. Deletion of two residues in the N- and C-extein regions important for splicing (ΔEY and ΔCF ^37,38^) abolished fluorescence in vivo (Fig. 1b), indicating that disrupting intein catalysis interferes with β-barrel reconstitution. The effect was weaker in vitro, where the ΔEYΔCF double mutant retained 68% of the original split GFP fluorescence (*Supplementary Info*). Intein halves associate electrostatically before splicing begins (K_D_ = 1.2 nM ^39^), which may reconstitute the barrel without splicing and account for the cell-free fluorescence in the deletion mutant.

To investigate how insert sequence affects GFP reconstitution, we fused an mCherry to the C-terminus of the split GFP (Fig. 1c), so that green fluorescence reports reconstituted GFP and red fluorescence reports mCherry as a proxy for the full-length translated protein. Since insert length can affect interaction between the inteins, we next cloned different lengths of disordered protein inserts into the SGR to assess their effect on reconstitution efficiency. The GG_7aa_ variant reconstituted with 63% efficiency (Fig. 1c), while inserts of 150, 300, and 450 aa lowered reconstitution efficiency further by 3.7%, 12.6%, and 20.3%, respectively, an average decrease of 4.6% for each additional 100 aa (Fig. 1d). As reconstitution efficiency beyond 150 aa decreases rapidly, insert length was capped at 150 aa throughout the rest of this study. Interestingly, even if reconstitution efficiency for the 150 aa insert was reduced by 3.7% relative to GG_7aa_, GFP fluorescence was reduced by 73.8% (*Supplementary Info*). The 19.9-fold higher reduction in GFP output suggests that differences in GFP fluorescence between inserts are primarily attributable to expression cost rather than to reconstitution efficiency.

### Excessive translation initiation reduces expression and restores growth

Our initial SGR design (Fig. 1) had a strong RBS for high translation initiation. To study how the expression cost of the SGR depends on initiation, we next constructed a 7-member RBS library spanning TIRs of ~100 to ~100,000 a.u., and used it to express sfGFP and SGR GG_7aa_ constructs from the constitutive J23119 promoter. For sfGFP, fluorescence increased up to a TIR of 1398, and then decreased (Fig. 2a). The inversion was more pronounced for the SGR (Fig. 2b), which expresses a longer protein and therefore has a higher burden. At the intermediate RBS of TIR 1398, SGR burden was so high that the construct was hard to maintain in culture, generating non-fluorescent sub-populations (*Supplementary Info*). A similar expression decline at high TIR was observed *in vitro* (Fig. 5a), indicating that the effect is not due to growth-linked feedback in living cells, but is intrinsic to elongation-limited translation at high TIR.

**Figure 2.**
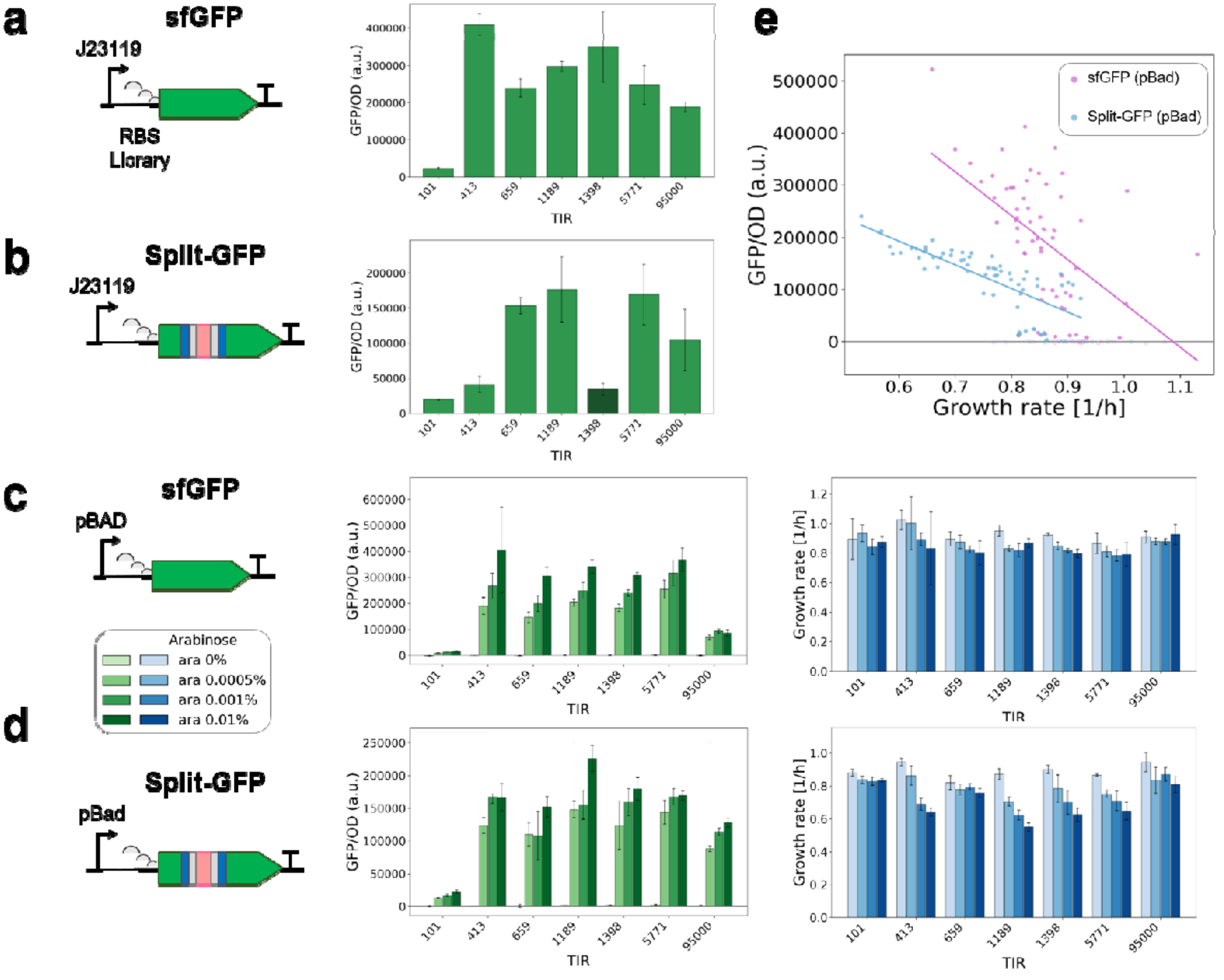
Effect of varying translation initiation on protein yield and host growth. **(a)** (left) Schematic of sfGFP controlled by the J23119 constitutive promoter and a 7-member RBS library; (right) plotted are mean GFP/OD values against translation initiation rate (TIR) on the RBS Calculator v2.1 scale. **(b)** (left) Schematic of Split-GFP (GG_7aa_) controlled by the J23119 constitutive promoter and the 7-member RBS library; (right) plotted are mean GFP/OD values against TIR. The TIR 1,398 variant is highlighted in a different colour, as it showed an unexpected multi-modal fluorescence distribution when analysed by flow cytometry (*Supplementary Info*). **(c–d)** (left) Schematics of sfGFP (c) and Split-GFP (GG_7aa_) (d), each controlled by the pBAD promoter and the 7-member RBS library; (middle) plotted are mean GFP/OD values and (right) mean specific growth rates (µ, per hour), both for varying arabinose concentrations and increasing TIR. **(e)** Mean GFP/OD against growth rate for the constructs shown in (c) and (d). All data in (a)-(d) are means ± s.d.; n = 3. Data in (e) are individual data-points; n = 84 per CDS (7 RBSes x 4 arabinose concentrations x 3 replicates).

To differentiate the effect of translation from that of transcription, given the high strength of the J23119 promoter ^40^, we replaced it with an arabinose-inducible pBAD promoter and varied mRNA copy number by changing inducer concentration (arabinose 0.0005% to 0.01% w/v). At every inducer level, high TIR beyond a point decreased expression for both sfGFP and SGR (Fig. 2c,d, middle panels). Interestingly, reduced expression at very high TIR was also accompanied by an increased growth rate (Fig. 2c,d, right panels), suggesting that extreme initiation lowers translation elongation by creating a ribosomal bottleneck on the mRNA and leaves more ribosomes available for growth ^6^. The growth recovery was more apparent at high arabinose concentrations where more mRNAs result in greater sequestration of elongation-limited ribosomes. Both expression reduction and growth recovery were stronger in the inducible constructs (Fig. 2a-d, *Supplementary Info*), which have less opportunity to adapt or mutate over 6 to 8 h of induction. GFP fluorescence plotted against growth rate confirmed an inverse relationship (Fig. 2e), consistent with resource re-allocation between proteome sectors resulting in an expression-growth trade-off ^6,41^. The slope was steeper for sfGFP (842 a.u. per h^-1^) than for the SGR (455 a.u. per h^-1^), highlighting the lower burden of the former.

### Short inserts resolve codon composition effects but not codon order

Differences in codon-specific elongation rates have little effect on protein output under initiation-limited translation, but become pronounced when elongation is rate-limiting ^18,42,43^. To ensure that translation stays elongation-limited in our SGR system, we continued using the strong RBS (TIR ~95,000 a.u.) used in the initial design (Fig. 1). We next tested if the SGR can resolve the effects of codon composition and codon order by cloning a library of short 10 or 20 aa inserts between the inteins, and expressing them using the strong promoter-RBS combination (Fig. 3a). We initially considered six codon metrics for insert design: (i) codon-frequency (CF, P(codon)) ^29^, (ii) relative fraction (RF, P(codon|AA)) ^44^, (iii) Codon Adaptation Index based on all genes (CAI, P(codon|AA)/P(codon_dominant_ |AA)) ^45^, (iv) CAI based on the 30 most expressed genes ^30^, (v) tRNA adaptation index (tAI) ^31^, and (vi) tRNA concentration (tRC) ^46^. We asked which of these metrics can differentiate the most expressed natural proteins from the least expressed ones in *E. coli* K-12 BW25113 ^47^, while exhibiting a large dynamic range of per-codon scores and a continuous, evenly dispersed rank-score profile (*Supplementary Info*). Based on these analyses, we took forward CF, tAI, and tRC for short insert designs. For each metric the inserts comprised (a) best codons, (b) worst codons, (c) increasing codon ramp, or (d) decreasing codon ramp, with 8 sequences per group (Fig. 3a). Increasing and decreasing designs of any metric have the same codon composition but reverse codon order.

**Figure 3.**
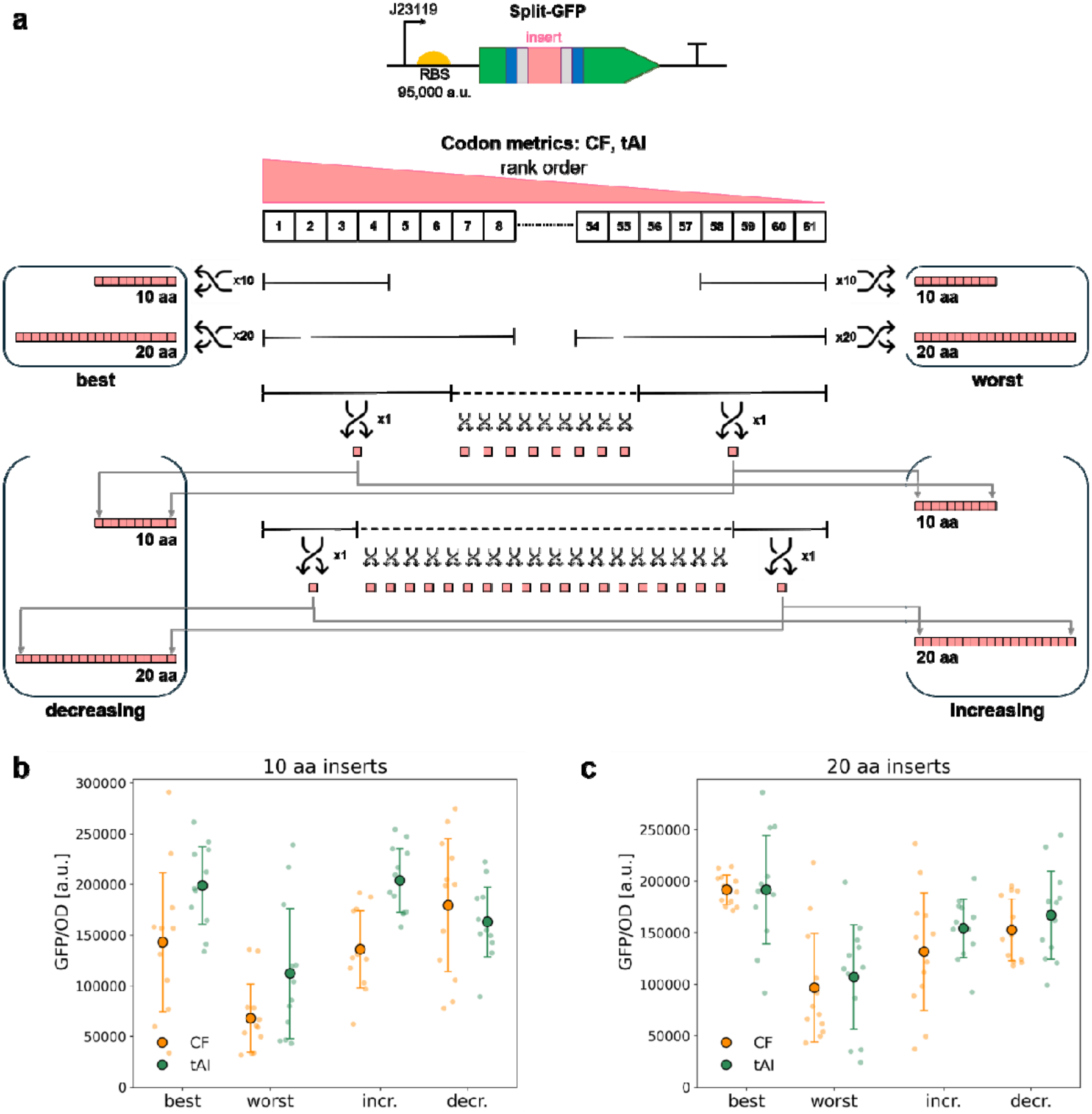
Effect of varying codon composition and order of short inserts on protein yield. **(a)** Design process for the “best” and “worst” codon-optimised inserts. For each metric (codon frequency, CF, or tRNA adaptation index, tAI), codons were sorted by their optimisation scores from high (left) to low (right). Highly optimised (“best”) inserts of 10 and 20 aa were designed by randomly picking codons from the “best” 4 and “best” 8 in the list, respectively, and poorly optimised (“worst”) inserts of 10 and 20 aa by randomly picking codons from the “worst” 4 and “worst” 8 in the list, respectively. Design process for the “increasing” and “decreasing” codon-optimised inserts: for the 10 and 20 aa inserts, the sorted list of codons is separated into 10 or 20 bins, respectively; codons are then picked randomly from each bin, starting at the beginning or at the end of the list, to generate the “decreasing” or “increasing” designs, respectively. **(b)** A spread of the individual data points, and a plot of mean GFP/OD, for SGR constructs carrying 10 aa inserts: best and worst, and increasing and decreasing, codon-optimised designs generated with CF or tAI. **(c)** As in (b), for SGR constructs carrying 20 aa inserts. Data in (b)-(c) are individual data-points and means ± s.d.; *n* = 12 per group (4 constructs x 3 replicates).

CF inserts exhibited 2.1-fold and 2-fold changes in mean expression between best and worst codon designs for 10 aa and 20 aa inserts (Fig. 3b,c), respectively, only the latter being statistically significant. For tAI designs, best inserts also expressed ~1.8-fold more GFP than worst inserts for both 10 and 20 aa length (Fig. 3b,c), both statistically significant. tRC designs showed no clear best-worst difference (*Supplementary Info*), and this metric was subsequently excluded. For all the three metrics, increasing versus decreasing ramps produced no significant expression difference at either insert length (Fig. 3b,c, *Supplementary Info*). These data confirm that in addition to length effects (Fig. 1d), the SGR can also capture codon composition effects for short insert sequences (Fig. 3b,c). However, the high noise in the data suggests that these insert lengths are too short for drawing precise conclusions, particularly about the effect of codon order.

### Multiple codon ramps increase expression 63-fold at fixed codon composition

To increase the effect of insert sequences on expression and reduce noise, we designed a library of longer inserts (150 aa) of increasing or decreasing codon optimisation, using either CF or tAI metric. Inspired by the N-terminal codon ramp observed in natural coding sequences ^17^, several studies have investigated re-creating the ramp by synonymous codon substitution near the N-terminus ^36,48^. However, such an approach also changes the global codon composition. The SGR system developed here allows us to vary only codon order, while holding codon composition constant. This enables us to test, to our knowledge for the first time, how codon order impacts translation elongation independent of global codon composition. Global codon optimisation metrics, such as CF and tAI, are geometric means over all codon positions; therefore, they are by definition insensitive to such codon order effects. A single ramp insert was designed by randomly selecting one codon each from 150 bins corresponding to a sliding window that moves along a codon list sorted in descending or ascending order according to the codon metric score (Fig 4a). Alongside 1-ramp designs (150 aa), we also built 2-ramp (75-75 aa) and 4-ramp (38-38-37-37 aa) variants of each sequence by alternately distributing the codons of the 1-ramp sequence (Fig. 4b), preserving codon composition and hence metric score.

**Figure 4.**
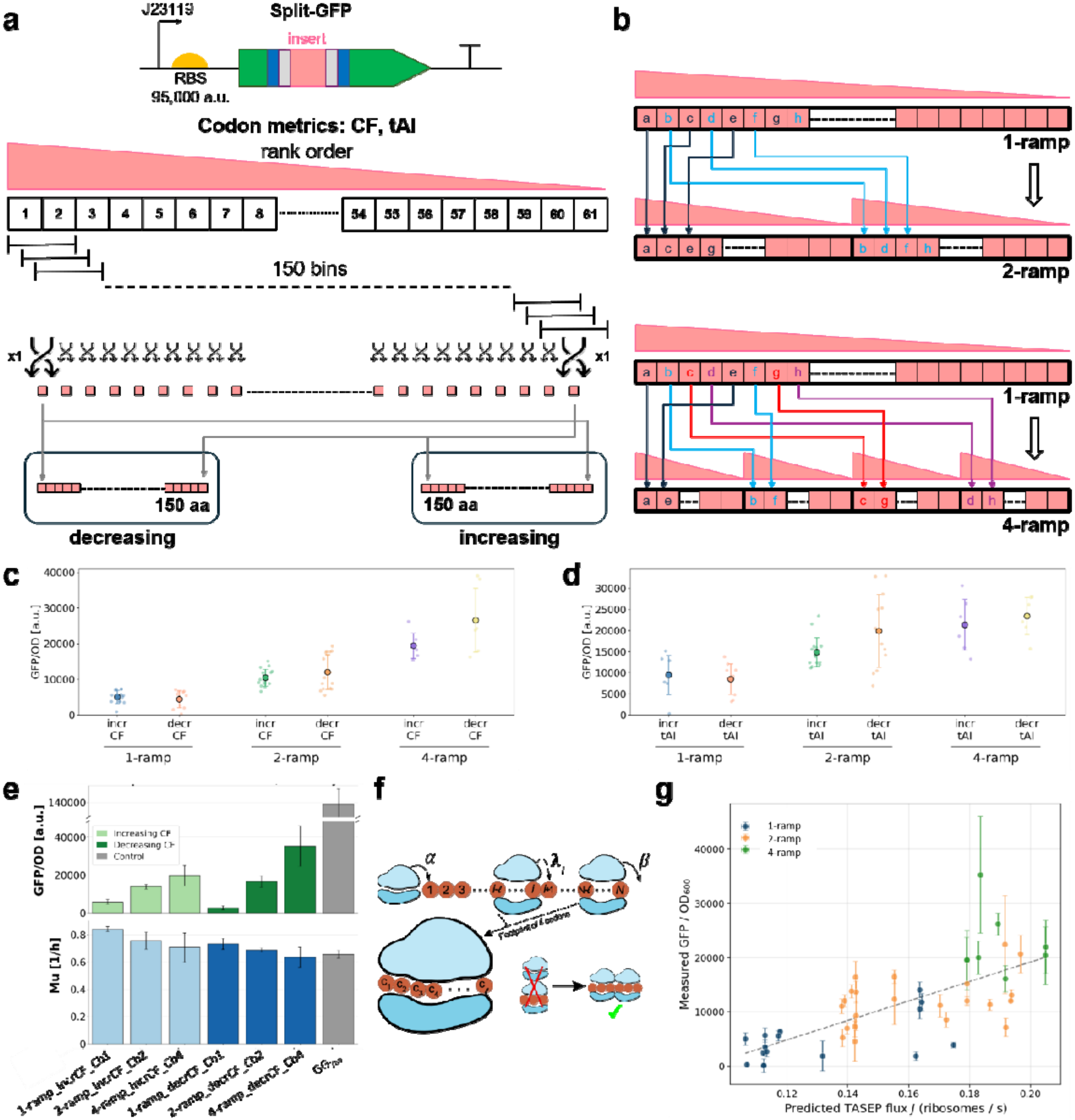
Splitting a codon ramp raises protein yield at a fixed codon composition. **(a)** Design process for the 150 aa “increasing” and “decreasing” codon-optimised inserts. For each metric (CF or tAI), codons were sorted by their optimisation from high to low and divided into 150 overlapping bins using a sliding window of 2 and a step size of 0.4. Inserts of 1-ramp “increasing” or “decreasing” design were generated by randomly picking 1 codon from each bin, from right to left or from left to right, respectively. **(b)** Inserts with different numbers of ramps were designed by changing the order of the codons of a given 1-ramp insert, such that total codon composition stays the same but codon order changes to generate 2 or 4 ramps. To generate the 2-ramp or 4-ramp versions from the 1-ramp version, consecutive codons were redistributed from left to right alternately into 2 or 4 new bins. **(c)** Mean GFP/OD of Split-GFP constructs containing 1-ramp, 2-ramp, or 4-ramp inserts of increasing or decreasing optimisation, designed using the CF codon metric. Plotted are the individual replicates and the mean per group. **(d)** As in (c), for inserts designed using the tAI codon metric. Data in (c)-(d) are individual data-points and means ± s.d.; *n* = 18 (6 constructs x 3 replicates) for 1 and 2-ramp constructs, and 6 (2 constructs x 3 replicates) for 4-ramp constructs. **(e)** Mean GFP/OD (top) and growth rate (bottom) for the 150 aa increasing (lighter shade) and decreasing (darker shade) inserts of the Cb variant (CF design metric), for all three ramp types: 1-, 2- and 4-ramp. Plotted are means ± s.d. (*n* = 3). **(f)** Schematic representation of the TASEP model. A ribosome initiates on the first codon at rate *α*, then moves from codon *i* to *i* + 1 at the specific elongation rate *λ*_*i*_, and exits from codon *N* at rate *β* = *λ*_*N*_. Each ribosome covers *l* codons. The ribosomes cannot overlap; so, a ribosome has to queue behind the leading one and can only advance when codon *i* + *l* is free. **(g)** Measured *in vivo* GFP/OD values against the predicted steady-state TASEP flux *J* for 150-codon 1-ramp (blue), 2-ramp (orange) and 4-ramp (green) inserts. Vertical error bars correspond to the standard deviation across biological replicates and horizontal error bars to the standard deviation across randomisation seeds during the stochastic simulations. The dashed line is the linear fit (*r* = 0.72).

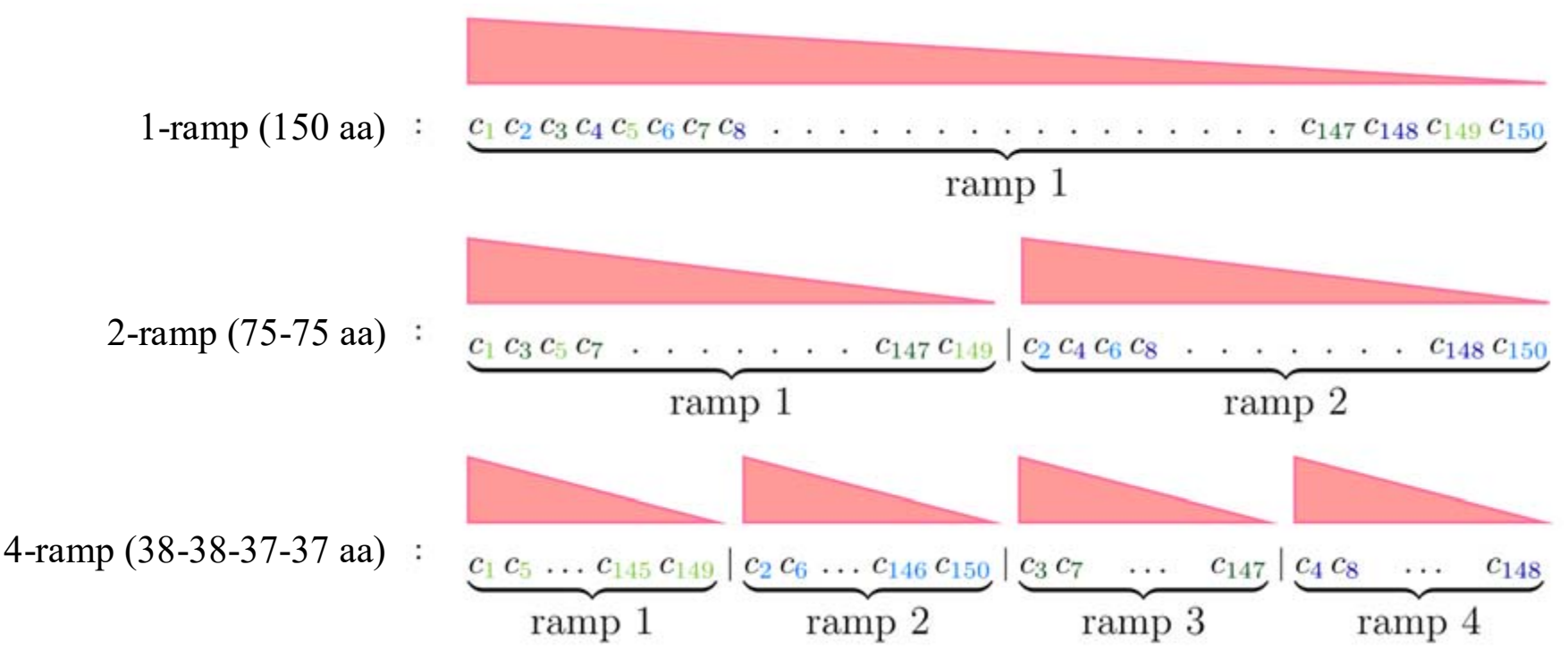

At fixed codon composition, expression increased with the number of codon ramps for both CF (Fig. 4c) and tAI (Fig. 4d) designs. More ramps gave higher expression: a maximum fold-change of 7.7-fold and a mean of 5.5-fold between 1-ramp and 4-ramp increasing CF inserts, and a maximum 12.9-fold and mean of 9.2-fold between their decreasing counterparts. For tAI, there was a maximum fold-change of ≥63.3-fold between 1-ramp and 4-ramp increasing inserts and of maximum 13.5-fold and mean 9.3-fold for the decreasing inserts. Increasing and decreasing pairs of the same ramp number did not differ clearly, although there was a mild tendency of decreasing multi-ramp designs to exhibit higher expression. Representative examples of CF ramp sets confirm the higher expression in 4-ramp designs, in both increasing and decreasing ramp orientations (Fig. 4e). Furthermore, investigating two 150 aa inserts of identical codon composition but decreasing single- or multi-ramp architecture in the inducible pBAD-RBS library revealed a steeper slope for the 4-ramp variant in the expression vs growth rate plot (*Supplementary Info*), indicating that translation is more efficient in the 4-ramp design than the 1-ramp design. In summary, at fixed codon composition multiple codon ramps in the middle of the coding sequence outperform a single ramp, for both increasing and decreasing codon optimisation.

To test whether ribosome queuing on the mRNA can explain the higher expression of the multi-ramp constructs, we turned to the Totally Asymmetric Simple Exclusion Process (TASEP) widely used to model ribosome traffic as non-overlapping particles moving in one direction, one site per codon and one particle per ribosome ^49–51^. Exclusion is the most important feature here, since a ribosome stalled on a slow codon delays every ribosome upstream of it (Fig. 4f). We simulated the TASEP on the full coding sequence of all 150 aa constructs using an initiation rate of α = 50 s^-1^ (*Methods*), several sets of which share codon composition but differ in ramp number. After excluding 9 constructs with fluorescence below the auto-fluorescence control, across the remaining 46 constructs predicted flux increased with ramp number (means of 0.130, 0.162 and 0.189 ribosomes s^−1^ for 1-ramp, 2-ramp and 4-ramp, respectively), as did measured GFP (means of 4788, 11984 and 22390 a.u., respectively) (Fig. 4g). A linear fit of GFP against predicted flux gave r = 0.72 and R_LOO_ = 0.69, where R_LOO_ is the coefficient of leave-one-out prediction-measurement correlation ^52^. The close agreement between r and R_LOO_ values suggests that the relationship does not depend on a few influential constructs.

Within each set of inserts of identical codon composition, mean predicted flux increased by 22% from one to two ramps (14 sets), by 24% from two to four ramps (8 sets), and by 51% from one to four ramps (6 sets). Flux increased in all 22 pairs of increasing ramp number, and measured GFP in 21 of them. Multiple codon ramps are therefore an effective way to increase protein translation, and a TASEP model accounts for the effect mechanistically. The multi-ramp result is also consistent with the wavelike distribution of several codon optimisation metrics that we observed when comparing the most- and least-expressed natural *E. coli* genes (*Supplementary Info*).

### Cell-free expression reveals growth-independent effects of codon order

To decouple expression from host growth, we tested PCR-amplified DNA from all our constructs in an in-house cell-free expression system specialised for linear DNA expression (*Methods*), prepared using an *E. coli* BL21 ΔRecBCD Rosetta 2 lysate ^53^. Cell-free expression does not eliminate resource limitations, as ribosomes, amino acids, energy substrates and other components remain finite in the lysate ^25,54,55^. Rather, it decouples protein production from cellular growth and the associated regulatory feedback mechanisms ^25,56^. Thus, differences between *in vivo* and *in vitro* expression can help distinguish translation-intrinsic sequence effects from those arising through cellular resource allocation and growth feedback.

We first investigated if the *in vivo* pattern seen for the SGR GG_7aa_, resulting in reduced GFP fluorescence after an intermediate RBS strength (Fig. 2b), was reproducible *in vitro* despite no growth feedback on the ribosomal pool. We found that endpoint GFP fluorescence decreased at very high TIR even in the cell-free expression system (Fig. 5a). Loss of GFP at extreme initiation is therefore a property of translation itself, explained by inefficient translation elongation due ribosomal overcrowding of the transcript. Next, we tested the 64 short inserts (10 and 20 aa) from the *in vivo* CF and tAI library (Fig. 3) in the cell-free expression system. For both CF and tAI, there was a trend for the best inserts to express more GFP at both lengths (Fig. 5b), although the differences were not statistically significant. Increasing and decreasing designs also did not show a clear tendency in either setting (*Supplementary Info*). The observation that noise is consistent between *in vivo* and *in vitro* GFP data from short inserts suggests that it is a limitation of insert length rather than an effect of host growth coupling.

**Figure 5.**
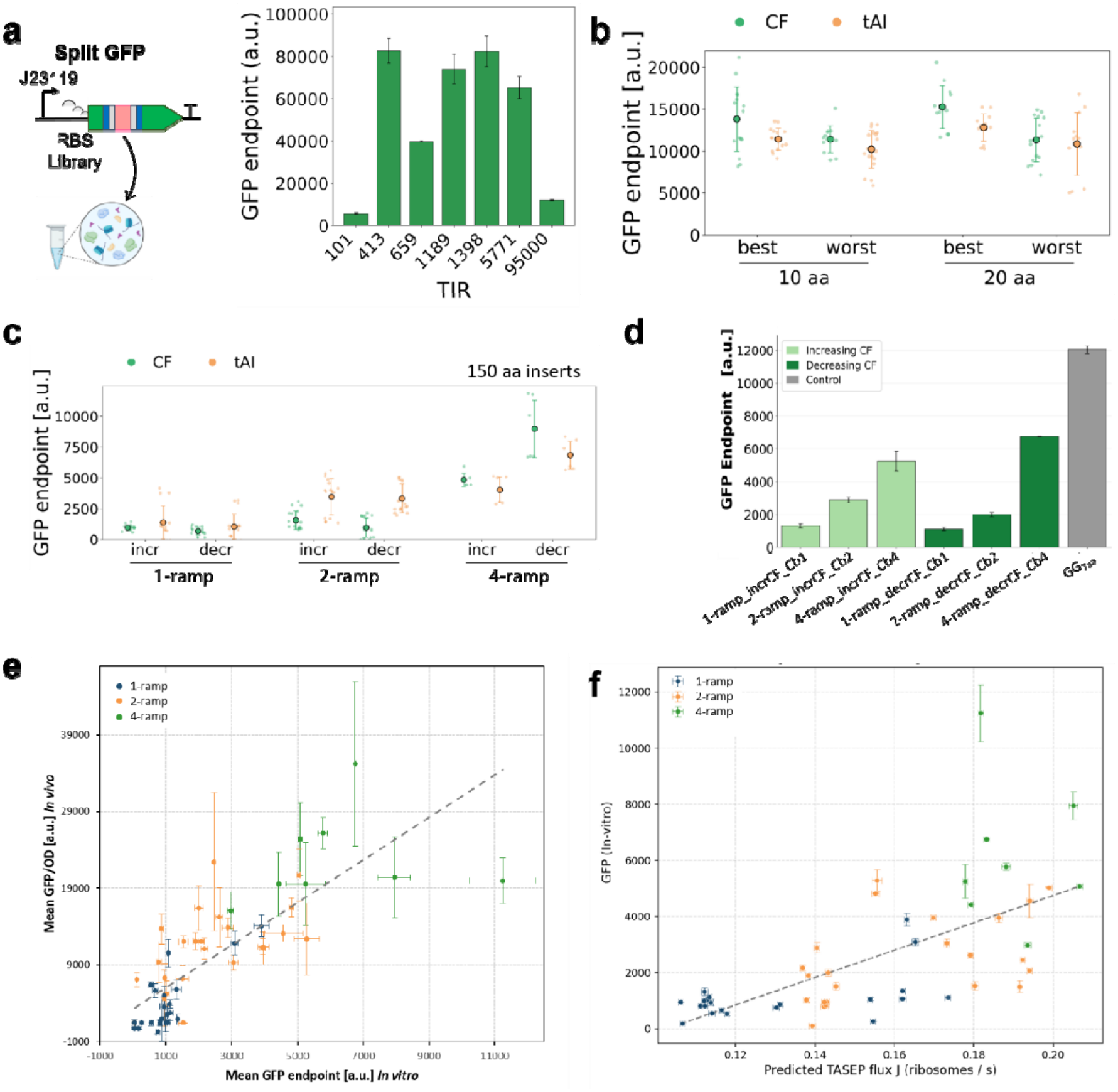
Cell-free expression reproduces the loss of yield at high initiation and the gain from multiple ramps. **(a)** Schematic of the Split-GFP gene containing the GG_7aa_ adapter, controlled by the J23119 constitutive promoter and the 7-member RBS library. Plotted are mean GFP endpoint values ± s.d. (*n* = 3) against increasing TIR, expressed from PCR-amplified DNA in a cell-free expression system. **(b)** GFP endpoint values of Split-GFP constructs containing 10 or 20 aa inserts of high or low codon optimisation, designed using CF or tAI. Plotted are individual data-points and means ± s.d.; *n* = 12 per group (4 constructs x 3 replicates). **(c)** GFP endpoint values of Split-GFP constructs containing 1-ramp, 2-ramp or 4-ramp inserts of increasing or decreasing optimisation, designed using CF or tAI. Plotted are individual data-points and mean ± s.d.; *n* = 18 per group (6 constructs x 3 replicates) for 1- and 2-ramp constructs, and n = 6 per group (2 constructs x 3 replicates) for 4-ramp constructs. **(d)** GFP endpoint expression for the increasing (lighter shade) and decreasing (darker shade) CF inserts of 1, 2 or 4 ramps for the Cb variant, and for the Split-GFP GG_7aa_ adapter construct (grey). Plotted are means ± s.d. (*n* = 3). **(e)** Mean *in vivo* GFP/OD values against the mean GFP measured in the *in vitro* cell-free expression system, for 150-codon 1-ramp (blue), 2-ramp (orange), and 4-ramp (green) inserts. Error bars correspond to the standard deviation across 3 replicates. The dashed line is the linear fit (*r* = 0.78). **(f)** Mean GFP measured in the *in vitro* cell-free system against the predicted steady-state TASEP flux *J* for the same 1-ramp (blue), 2-ramp (orange) and 4-ramp (green) 150-codon inserts. Vertical error bars correspond to the standard deviation across 3 experimental replicates and horizontal error bars to the standard deviation across randomisation seeds during the stochastic simulations. The dashed line is the linear fit (*r* = 0.66).

When testing the long inserts (150 aa) from the *in vivo* library (Fig. 4) in the cell-free expression system the ramp-number effect was clearly reproduced (Fig. 5c), confirming that the translation-efficiency advantage of multiple ramps is independent of host growth coupling. Representative examples of CF ramp sets confirm this behaviour for both increasing and decreasing ramp orientations (Fig. 5d). Increasing and decreasing designs of the same codon composition again did not differ significantly, except for the 4-ramp inserts, where decreasing designs expressed significantly more for both metrics (Fig. 5c). Together with a similar trend seen *in vivo* (Fig. 4c), the *in vitro* data demonstrates that for 4-ramp inserts the direction of the ramp has an additional effect. For CF inserts, moving from 1 to 4 ramps increased expression by a maximum of 4.2-fold and a mean of 4-fold for increasing designs. For decreasing CF designs, expression increased by a maximum of 11.9-fold and a mean of 8.9-fold. Similarly for increasing tAI inserts, moving from 1 to 2 ramps and 1 to 4 ramps increased expression by a maximum of 76.1-fold and 3.9-fold, respectively. For decreasing tAI designs, expression increased by a maximum of 7.08-fold and a mean of 6.8-fold.

Comparing all long insert *in vivo* and *in vitro* data, we find that GFP production increased with ramp number for both metrics (Fig. 5e). At four ramps, relative expression continued to rise *in vitro* while plateauing *in vivo*, consistent with a growth-linked resource feedback that caps protein production in growing cells. Consequently, while direction and ordering matched across the two experimental settings, the global dynamic range was higher *in vitro*. Most markedly for the decreasing CF designs, the *in vivo* comparison gave ≥50.7-fold dynamic range against ≥216.4-fold *in vitro*.

Flux predicted using the TASEP model also correlated with endpoint *in vitro* GFP for 52 long inserts (r = 0.66, R_LOO_ = 0.62) (Fig. 5f). As *in vivo, in vitro* GFP increased with ramp number (means of 1250, 2480, and 6183 a.u. for one, two and four ramps, respectively) and increased in 18 of the 22 sets of consecutive ramp architectures, against 21 of 22 *in vivo*. In summary, multi-ramp design increases protein expression both *in vivo* and *in vitro*, an effect captured by the TASEP model in both experimental conditions.

### Evenly spaced slow codons break one long ribosome jam into several short ones

In heterogeneous TASEP, the steady-state ribosome flux depends not only on the number and translocation rates of slow codons but also on their spatial organisation ^51^. A slow codon cluster affects flux not only through its own reduced translocation rate but also by reducing the chance of an empty site downstream ^57^. Consequently, closely clustered slow codon sites interact and suppress throughput, which only recovers as separation between the sites grows ^58,59^. In our single-ramp insert design, all slow codons are clustered closely at one end likely forming a long bottleneck of ribosomes ^59^. In our multi-ramp insert design, slow codons are evenly spaced along the insert likely mitigating the ribosomal congestion.

To determine how ramp number shapes ribosome movement, from the TASEP simulations done previously on the long insert data (Fig. 4g) we obtained the density profile *ρ*(*i*) (*Methods*), the steady-state probability that a ribosome head is situated at codon *i*. Summed over a footprint of 10 codons, *ρ* gives the probability that codon *i* is occupied by a ribosome and therefore shows where traffic jams form (*Methods*). Profiles for a representative set of 1, 2 and 4 ramps (Fig. 6a-c) show coverage close to 1 upstream of the insert sequence for all three architectures (means of 0.97 to 0.98), indicating that the queue extends back to the start of the coding sequence and prevents further initiation. Within decreasing-ramp inserts, severe jams, defined as regions of coverage above 0.76 (*Methods*), formed a single 142-codon jam with one ramp. With two and four ramps, they were split into two and four jams, whose longest spans were 69 and 34 codons. All these lengths are median values across constructs.

**Figure 6.**
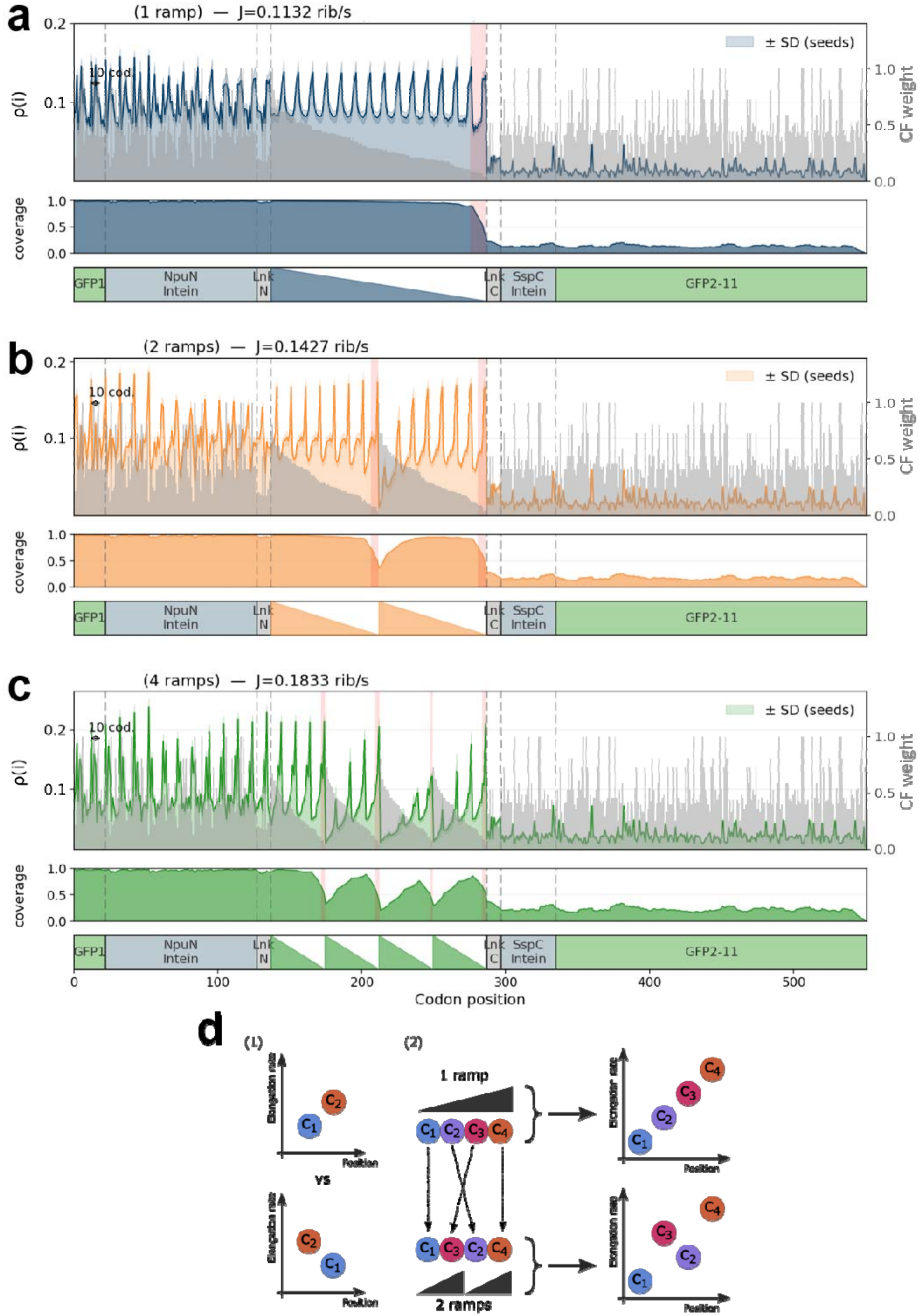
Splitting a ramp breaks one long ribosome queue into several short ones. **(a–c)** Ribosome density (left y-axis) and codon coverage by ribosomes along the coding sequence, for the 1-ramp (a), 2-ramp (b) and 4-ramp (c) decreasing CF designs of the Cb variant. Grey bars represent the codon-frequency weight of each codon (right y-axis) and red bands the slow codons, where the codon weight is below 0.1. Each coding sequence design is shown below its coverage profile, with the ramps represented as triangles. The shaded band around each density profile is the standard deviation across randomisation seeds, and the predicted steady-state flux *J* is given above each panel. Splitting the ramp shortens the queue upstream of the first group of slow codons, lowering the coverage as the number of ramps increases. **(d)** Schematic of the effect of codon order on the elongation rates a ribosome encounters. Two codons (1) sorted by increasing or decreasing elongation rate result in the ribosome meeting the rates in a different order, even though the codon composition remains the same. Four codons (2) are sorted by increasing elongation rate. Switching *c*_2_ and *c*_3_ preserves the codon composition but splits the single ramp into two shorter ones, so that the same rates are again met in a different order.

Two analytical results confirm this at the smallest scale at which the question can be posed (Fig. 6d). In the minimal model of two codons *c*_1_ and *c*_2_ with a footprint of one codon, the flux can be computed exactly, and the sequences *c*_1_*c*_2_ and *c*_2_*c*_1_ differ whenever their elongation rates differ (*Supplementary Info*). Codon order therefore affects flux, and hence the protein production rate, independently of codon composition. In the minimal four-codon case, the shortest that can be split into two ramps, a computer-assisted symbolic proof shows that the single ramp *c*_1_*c*_2_*c*_3_*c*_4_ and the two-ramp sequence differ in flux, the two-ramp sequence being higher for both increasing and decreasing ramps once the initiation rate is high enough (*Supplementary Info*). Splitting a single ramp into multiple ramps therefore raises flux, and the coverage profiles show the corresponding fragmentation of one long jam into several short ones (Fig. 6a-c).

## Discussion

A linear rheostat sets resistance in an electrical circuit through the length and material of the element under its wiper. Similarly, the SGR sets the resistance in a translation circuit through the length and codon composition of its insert sequence. An insert placed between the inteins must be translated in full before the GFP β-barrel reconstitutes (Fig. 1b). Therefore, the output flux (rate of GFP production) is dependent on the SGR’s translation resistance, by analogy with the translational conductance in the resistor-network interpretation of the bacterial growth laws ^7^. Importantly, the translation resistance can also be assessed independently of cellular growth using cell-free expression. The persistence of sequence-dependent effects in this system, including the increased output in multi-ramp codon designs (Fig. 5c), indicates that variable translation resistance is an intrinsic property of the coding sequence rather than solely a consequence of cellular resource allocation or growth feedback.

Previous work has reported saturation of expression in *E. coli* at very high RBS strength, rather than inversion ^19^. We find that beyond a TIR of ~1400, excessive initiation reduces fluorescence output from the SGR both in *vivo* and *in vitro*, while restoring cellular growth in the former. These results were also seen *in vivo* using RBS libraries with 6 different insert sequences (Fig. 2c-d, *Supplementary Info*). Our unorthodox finding confirms observations in a previous study that reported expression reduction at high translation initiation in *E. coli* and hypothesised that it is caused by a ribosomal density-induced translation arrest mechanism ^60^. Furthermore, a kinetic model of bacterial translation has proposed a collision-stimulated abortive termination (CSAT) ^42^, triggered by ribosomal stalling due to amino acid starvation. Excessive initiation in yeast reduces expression due to collision-triggered abortive termination or endonucleolytic cleavage ^61^, while translation output in mammalian cells is reduced at high ribosome load via translation-dependent decay ^62^. Although these mechanisms have not been explicitly confirmed in *E. coli*, enabling molecular machinery for them does exist: HrpA-mediated rescue of stalled ribosomes ^63^, or SmrB-mediated cleavage of the mRNA upstream of a stalled ribosome ^64^. Another plausible mechanism is a translational frame-shift due to ribosomal collisions, previously reported in an *E. coli* PURE *in vitro* expression system ^65^.

We found that the resolution of the output from the SGR was dependent on insert length. At 10–20 aa, codon composition separated best from worst designs, whereas changing codon order did not produce a detectable effect. This was surprising given previous reports of a few codon changes altering protein synthesis by up to two orders of magnitude, highlighting the disproportionate influence of local elongation bottlenecks on overall protein output ^15,43^. However, it is worth noting that many such studies observe the strong effects by inducing ribosomal stalling by amino acid or charged tRNA depletion ^15,43,66^. At 150 aa of insert length, codon order dominated in our results: redistributing identical codons from 1-ramp to 4-ramps raised expression level 63.3-fold for increasing and 13.5-fold for decreasing designs, a trend that was reproduced in the cell-free expression system. Clusters of slow codons, and especially repeats of one rare codon, should stall ribosomes when local demand outpaces re-aminoacylation, which sets codon translation rate ^66^ and can be limited by amino-acid supply ^67^ or aminoacylation kinetics ^15^. Consecutive AUA codons indeed depress expression in *E. coli* ^*11*^. We obtained these results without amino acid or tRNA depletion, *in vivo* in defined media supplemented with all amino acids, and *in vitro* in a cell-free expression system with overexpressed rare tRNAs.

To our knowledge, this is the first experimental evidence that several codon ramps in the middle of the coding sequence smooth ribosomal traffic better than one and increase translation efficiency. Because global codon metrics like CAI and tAI are geometric means over all codon positions, such codon order differences are invisible to them. Our findings have implications for the rational design of protein coding sequences. Current codon optimisation strategies primarily focus on codon identity and abundance ^22,68,69^, whereas our results demonstrate that spatial organisation of codons can independently determine protein yield and expression burden. In particular, distributing slow codons across multiple regions rather than concentrating them into a single continuous ramp can substantially increase ribosomal flux without changing overall codon composition. Incorporating spatial codon organisation into sequence-design algorithms could therefore provide an additional means of tuning protein expression, particularly when the encoded amino-acid sequence or desired codon composition is fixed.

A TASEP model provides an explicatory mechanism. Predicted flux is in good agreement with the measured GFP output and rises monotonically with ramp number. The ribosomal occupancy profiles show how a single 142-codon ribosomal queue gets distributed into four queues of at most 34 codons each. Based on the above theory, it emerges that establishing regular spacing between slow codons is a plausible strategy for maximising throughput by minimising ribosomal bottleneck interactions. This is also consistent with modelling results that scattered unfavourable codons have relatively little effect compared with contiguous clusters, which substantially reduce protein synthesis ^70,71^. It is therefore notable that in several bacterial genomes studied, long uninterrupted stretches of slow-translating codons are found to be avoided ^72^.

## Methods

### Plasmid construction, strains and culture conditions

All constructs were assembled using standard Golden Gate cloning protocols (New England Biolabs) from 50 fmol of backbone and a 5:1 molar ratio of insert to backbone. Each 20 µL reaction contained 16 µL of DNA in water, 2 µL of T4 ligase buffer, 1 µL of T4 ligase, and 1 µL of either BsaI or BsmBI as the type IIS enzyme. Cloning was performed in *E. coli* TOP10 or Mach1 cells, and all final *in vivo* measurements were carried out in *E. coli* MK01 ΔrecA, derived in this work from the *E. coli* MK01 strain (Addgene# 195090 ^73^) using a CRISPR-Cas9 genome editing protocol ^74^. Cell-free experiments used a lysate prepared from *E. coli* BL21 ΔRecBCD Rosetta 2 harbouring the pRARE2 plasmid ^53^. Strains were grown overnight in LB medium supplemented with 100 µg/mL ampicillin for plasmid maintenance, and diluted on the day of the experiment into M9 medium (1 mM MgSO_4_, 1× non-essential amino acids (ThermoFisher 11140050), 1× essential amino acids (ThermoFisher 11130051), 1% (v/v) glycerol, 1× M9 salts, 3 mM NaOH) containing 100 µg/mL ampicillin.

### Insert design and cloning

Short inserts (10 and 20 aa) were designed with three codon metrics (CF, tAI and tRC), and long inserts (150 aa) with CF and tAI only. For each metric, codons were sorted by optimisation score, high to low. Short inserts formed four groups of 8 sequences per group: best, worst, increasing and decreasing ramp (Fig. 3a). Best inserts drew codons at random from the best 4 (10 aa) or best 8 (20 aa), worst inserts from the worst 4 or 8, respectively. Ramped inserts were built by splitting the codon list into 10 or 20 consecutive bins and picking one codon per bin at random, from the start for decreasing designs and from the end for increasing designs. The two (decreasing and increasing designs) therefore share a codon composition and differ only in order. The 1-ramp long-insert (150 aa) library followed the same principle, with 150 overlapping bins (sliding window 2, step size 0.4), with one codon picked at random per bin, left to right for decreasing and right to left for increasing (Fig. 4a). 2-ramp (75-75 aa) and 4-ramp (38-38-37-37 aa) variants were made by redistributing consecutive codons of the 1-ramp sequence alternately into two or four bins, preserving composition and metric score (Fig. 4b). Short inserts were ordered as oligo pairs (Eurofins Genomics) and annealed, and long inserts with flanking BsaI sites were ordered as gene fragments (Twist Bioscience) and PCR amplified. Both were cloned into the BsaI-digested SGR GG_7aa_ vector, cloning verified by Sanger sequencing across the insert, and sequence-confirmed clones transformed into *E. coli* MK01 ΔrecA. Insert sequences and plasmid maps are included in the *Supplementary data* files.

### Plate reader measurements for *in vivo* growth and expression

Overnight cultures were grown in a 96-well deep-well plate containing 1 mL of LB with ampicillin. Three independent colonies of the same strain were always measured in the same experiment, alongside an autofluorescence (AF) control (empty pSEVA191 vector) and a positive control (split GFP GG_7aa_ construct). 5 μL of the overnight culture were diluted into 195 µL of fresh M9+ampicillin in Plate-1 (Corning 96-well black plate, FisherScientific 10530753) and grown at 37 °C, with 282 cpm orbital shaking (3 mm amplitude) in a Biotek Synergy HTX plate-reader, until strains reached exponential phase (OD_600_ 0.2-03). At that point, 10 µL was transferred into 190 µL of fresh M9+ampicillin in Plate-2, which was run to exponential phase and sub-cultured the same way into Plate-3, and ran until the following day. At the end of Plate-2 and in the exponential phase of Plate-3, 10 μL culture was transferred to 1× phosphate-buffered saline (PBS) + 2 mg mL^−1^ kanamycin, and stored at 4 °C for later flow cytometry analysis. Concentrated arabinose stocks in water were prepared to achieve upon 100x dilution the final concentrations of 0.0005, 0.001 and 0.01% (w/v). For induction experiments, 2 µL of the arabinose stock was added to each well after the first plate had run for ~1.5 h, and to every subsequent plate together with the medium.

OD_600_ and GFP data were processed using a custom Python script. Data from the three plates were merged into a single time course, and the blank (the mean OD_600_ of the medium-only wells across the experiment) was subtracted from all wells that contained cells. For each well, the blank-subtracted OD_600_ values >0.02 from Plate-3 were used to select time windows of 8 consecutive time-points (~2 h) with an exponential fit of R^2^ ≥ 0.95. From these, the window with the steepest slope, the time derivative of ln (OD_600_), was identified to obtained the Specific Growth Rate (µ_max_) of the sample. GFP/OD_600_ values were taken at the corresponding 8 time-points and averaged to obtain the raw GFP expression (GFP/OD_600_) from the sample. Mean of 3 replicates of the same construct was taken and the standard deviation calculated. To obtain the AF-corrected GFP/OD_600_ value for each construct, the mean GFP/OD_600_ of the AF controls from the same plate was subtracted from it. AF-corrected GFP/OD_600_ values for 12 constructs (150 aa inserts) fell below the limit of detection (LOD), defined as the mean + 3 SD of the AF-corrected GFP/OD_600_ values of the AF control wells (n = 3) on the same plate ^75^. GFP expression from these constructs was therefore considered indistinguishable from autofluorescence. To allow fold-change comparisons, their values were set to the LOD, so the resulting fold changes are bounds rather than point estimates, following a previous approach ^76^. These fold changes are reported as ‘≥’ values (*Supplementary Info*) and were excluded from statistical tests.

### Flow cytometry analysis

Samples consisting of cells in 1× PBS with 2 mg/mL kanamycin were analysed on an Attune NxT flow cytometer (ThermoFisher) fitted with a Cytkick autosampler and fed using 96-well plates. Approximately 50,000 bacterial events were recorded per sample, with dead cells and debris excluded by FSC and SSC thresholds of 100 and 500, respectively. GFP fluorescence was excited at 488 nm and collected through a 530/30 nm filter (BL1 channel), and RFP fluorescence excited at 561 nm and collected through a 620/15 nm filter (YL2 channel). Voltages were set at FSC 265, SSC 273, BL1 278, and YL2 460 for all experiments. Data were exported using Attune Cytometric v5.3 and analysed with custom Python scripts. Per-sample GFP and RFP values were taken as the median of the fluorescence distribution in channels BL1-H and YL2-H, and the mean and standard deviation of these medians are reported over N = 3 replicates.

### Cell-free extract preparation

Cell-free lysate preparation followed our previously published protocol for linear DNA templates ^77^, except for the use of a cell disruptor for cell lysis. Briefly, an isolated colony of *E. coli* BL21 ΔRecBCD Rosetta 2 strain was grown overnight in 40 mL of 2×YT+P media (+10 µg/mL chloramphenicol) at 37 °C and 180 rpm, diluted 100-fold the next morning into 4 L of fresh medium and grown in 4 × 5 L flasks to an OD_600_ of 1.5-2. Cultures were chilled on ice, washed several times by centrifugation and resuspension cycles before weighing and freezing down the cell pellet at −80 °C. On the day of the lysis, pellets were thawed on ice for 1–2 h and resuspended in freshly prepared S30A+DTT, using 0.9 mL of buffer per gram of cell weight. The resuspension was lysed in a cell disruptor (One Shot Cell Disruptor, Constant Systems) at 1 kbar for one cycle and the lysate centrifuged at 12,000 × g for 30 min at 4 °C. The supernatant was next incubated at 37 °C and 180 rpm for 1 h, and then re-centrifuged. The supernatant after the last centrifugation step was aliquoted into fresh 1.5 mL tubes and frozen at −80 °C until further use. One aliquot of the lysate was thawed and used for buffer calibration in order to determine the best concentrations of Mg-glutamate and K-glutamate to maximize protein production. The optimal buffer composition determined was then used throughout for all subsequent cell-free experiments.

### Template DNA preparation and cell-free expression reactions

Linear DNA was amplified with Q5 High-Fidelity DNA polymerase (M04925) using an annealing temperature of 72 °C and an extension time of 1.5 min. After PCR, the reaction was DpnI-treated for 1 h at 37 °C, followed by inactivation for 20 min at 80 °C, and band verification on a 1% agarose gel. PCR reactions were purified with the Monarch Spin PCR Cleanup Kit (5 µg) (T11305), and DNA eluted in 10 µL of nuclease-free water and quantified with the Qubit 1× dsDNA BR Assay kit (Q33265).

For the cell-free expression reaction, an optimal master mix was prepared with 8 mM Mg-glutamate, 80 mM K-glutamate, 1.5 mM amino acids, 1× energy mix, 2% PEG-8000, nuclease-free water, and the previously thawed cell-free extract, and mixed by gentle vortexing for 1-3 s immediately before pipetting. For each construct, a 31.5 µL master mix was prepared for 3 technical replicates that contained 23.63 µL of the optimal master mix and 7.88 μL of linear DNA template (in nuclease-free water) to achieve end DNA concentration of 20 nM. After gentle vortexing, 10 µL each of the construct-specific master mix was transferred into 3 separate wells (replicates) in a 384-well plate (ThermoFisher 242764). The filled plate was sealed with clear polyolefin tape (Thermo 232701), and the plate spun at 600 × g for 30 s. GFP fluorescence was measured at 30 °C for 8 h with linear shaking (360 cpm, 6 mm amplitude) and 5 min intervals in a Biotek Synergy HTX plate-reader. Blank-subtracted endpoint values or slopes of the recorded GFP fluorescence curves were used to compare GFP expression or production rates between samples. Blank-corrected endpoint GFP values for 3 constructs (150 aa inserts) fell below the limit of detection (LOD), defined as the mean + 3 SD of the Blank-corrected endpoint GFP values of the Blank control wells (n = 3) on the same plate ^75^. GFP expression from these constructs was therefore considered indistinguishable from the Blank. To allow fold-change comparisons, their values were set to the LOD, so the resulting fold changes are bounds rather than point estimates, following a previous approach ^76^. These fold changes are reported as ‘≥’ values (*Supplementary Info*) and were excluded from statistical tests.

### TASEP implementation

The ribosomal translocation dynamics was simulated with the Gillespie algorithm ^78^. Each simulation starts from an empty mRNA, with measurement beginning only after a mixing time long enough for the flux and profiles to be largely independent of the initial condition. The time to steady-state grows with the rate contrast of the codon table and the length of the coding sequence. Each run comprised a mixing time of 1,000 s followed by a measurement window of 13,500 s, giving a total simulated time of 14,500 s. Steady-state was checked *a posteriori* by verifying that the mean flux over the first and second half of the measurement window differed by less than 1%. Every construct was simulated with 1,000 independent seeds, and the mean over seeds is reported with the standard error (*Supplementary Info*). The code is written in Python 3.12.8 and uses the numpy, pandas, numba, scipy, openpyxl and matplotlib libraries.

### Modelling codon elongation rates

Elongation rates for the TASEP model were determined from the GenScript *E. coli* codon usage table (*Supplementary Info*, retrieved Oct-2021 ^79^). For each codon *c*, we took the usage frequency per 1000 (*f*_*c*_) from the table, and normalised it by the largest value in the table (*f*_*max*_ = 48.4 per 1000 for ‘CGT’). The resulting weights *ω* _*c*_ were then scaled by the maximal ribosome elongation rate in *E. coli, λ*_*max*_ = 20 codons/s ^80,81^, giving their elongation rate λ_*c*_

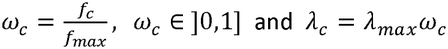

so that the most frequent codon is translated at that maximal rate. Since the normalisation is done over all codons, not within each synonymous family, the weight reflects both how often the amino acid occurs and which synonymous triplet is preferred to encode it. The resulting codon rates fall within the range [0.868,20] codons/s.

### Stochastic model of translation

The full coding sequence (GFP1, NpuN intein, GS-linkers, insert, SspC intein and GFP2-11), without its stop codon, is modelled as an open chain of L sites, one site per codon. Each ribosome covers a footprint of *l* = 10 codons, consistent with reported values ^82^,^83^. The codon site *i* of the ribosome head is tracked, with a ribosome covering codons *i* − *l* + 1 to *i*. The state of the system is *η*(*t*) = (*η*_*i*_(*t*))_*i*∈[[1,L]]_, where *η*_*i*_(*t*) ∈ {0, 1} is the occupation of site *i* at time *t* by a ribosome head. Three events are defined, with their associated rates:

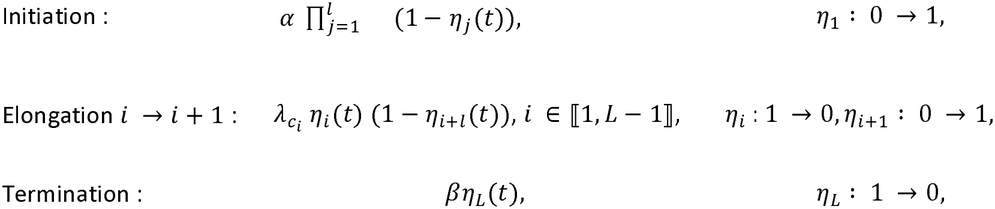

Initiation requires the *l* first codons to be free,, in order that an entering ribosome will not overlap with the one ahead of it. Every elongation step preserves this spacing, so checking codon *i*+ *l* is enough to ensure that ribosomes never overlap. After reaching the last codon, the ribosome terminates and dissociates, freeing the last *l* codons at once.

Since all long-insert (150 aa) constructs share the same promoter and ribosome binding site, the initiation rate *α* is treated as identical for all of them. In our simulations, flux reaches a plateau at low *α* values. Initiation is therefore not expected to limit the flux, and *α* was set to 50 s^−1^ for every construct (see *Supplementary Info*). The termination rate is the rate of a hop from the last codon, 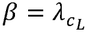. In our case 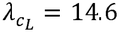 codons/s, which vastly exceeds the flux *J* of every construct in the library, with the highest observed flux ~0.40 ribosomes/s. Termination is therefore not rate-limiting, and the flux in our model is largely insensitive to it.

The coding sequence outside the insert is codon-optimised; so, the insert is the rate-limiting section of the chain. The quantity of interest is the stationary ribosome flux *J*, the mean number of ribosomes leaving the coding sequence per unit time:

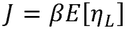

At steady state, once the system no longer depends on its initial condition, conservation of the particles makes *J* equal to the mean rate at which ribosomes move codon *i* to codon *i*+ 1, for every *i*:

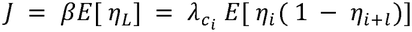

Each ribosome leaving the sequence produces one protein, and that is the rate of protein production.

### TASEP density and coverage profiles

The simulation returns two ribosome density profiles (Fig. 6a-c). The head density *ρ*(*i*) = *E*[*η*_*i*_] is the probability that codon *i* carries a ribosome head, allowing ribosomes to be counted and located. The coverage *cov*(*i*) is the probability that codon *i* is occupied by any part of a ribosome. It can also show which sections of the coding sequence are loaded and which are empty.

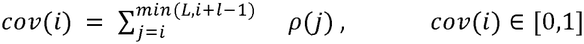

To highlight the congested regions on the coverage profiles, we chose a threshold derived from literature. In the reference case of a long homogeneous lattice, for particles of size *l*, the stationary flux *J*(*ρ*) = *λρ*(1 − *lρ*) / (1 − (*l* − 1)*ρ*) is maximal at 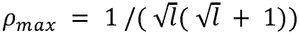 ^49^,^84^ (*Supplementary Info*). The head density is the same at every codon of such a lattice, so that the two variables are related by *cov* = *lρ*, and the flux is maximal at :

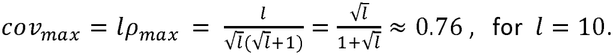

Below *cov*_*max*_, the flux increases with the coverage, but above it, ribosomes may queue behind each other and the flux decreases.

In our case, the elongation rates *λ*_*i*_ are different from one codon to another. Since *λ* is only a multiplicative factor in *J*(*ρ*), a slower codon lowers the maximal flux that can be reached locally, but not the density at which it is reached ^85^, so this threshold can still be used. This value holds for infinitely long sequences, when rates and densities are averaged over *l* codons. Because our sequences have a finite length, *cov*_*max*_ is used as an approximate threshold, but not as a strict boundary. At steady state, the flux is the same for every codon over the sequence, so that a region of high coverage does not carry a reduced flux. When the coverage is above the *cov*_*max*_ value, more than *l* codons just upstream of a slow section, this region can be interpreted as a queue of ribosomes held back by this section ^84,86^.

### Relating the simulated flux to the measured expression

The simulated flux was related to the measured GFP expression, *GFP*/*OD*_600_ ≈ *aJ* + *b*, by ordinary least squares, the two coefficients setting a single scale shared by all constructs. The simulated fluxes involve no parameter directly fitted on the library measurements, so the resulting ranking of the constructs comes only from the simulations. Since each terminating ribosome produces one reconstituted GFP, the fluorescence per cell is expected to be proportional to the ribosome flux, making a linear relation the natural choice. Two quantities are reported: the Pearson correlation coefficient *r* ^87^, and the leave-one-out cross-validation coefficient *R*_*LOO*_ ^52^. Because *r* is computed on the same constructs that determine the fit, it measures how well the relation describes the data rather than how well it predicts a new construct. Leave-one-out cross-validation coefficient *R*_*LOO*_ addresses this by assessing how well a fit on *n* − 1 points predicts the single held-out point. It evaluates the predictive performance of the linear relation on constructs excluded from each individual fit. A small difference between *r* and *R*_*LOO*_ indicates that the observed correlation is relatively robust to the removal of individual constructs ^52^,^88^.

## Acknowledgements

We thank Roman Luchko for early construct designs, Ivan Rouffilange for help in cloning, Aisha Elsawah for valuable advice on cell-free extract preparation, and Paul Ahavi for advice on genome editing. We also thank Misaal Bedi for preliminary work on a related mathematical model. We acknowledge funding support from INRAE’s MICA department and DIGIT-BIO metaprogramme (project COSTXPRESS, and PhD scholarship to MH), and Université Paris-Saclay’s *Structure et Dynamique des Systèmes Vivants* (SDSV) doctoral school (PhD scholarship to MH). This research was funded in part by the French National Research Agency (ANR) under the projects COSTXPRESS (ANR-23-CE45-0013), and PEPR Tbox4BioProd (ANR-22-PEBB-0012). Claude Opus-series models (Anthropic) were used for literature search and language editing. The authors have verified all references, reviewed and edited the text, and take full responsibility for the content.

## References

1. Khalil, A. S. & Collins, J. J. Synthetic biology: applications come of age. Nat. Rev. Genet. 11, 367–379 (2010).

2. Brooks, S. M. & Alper, H. S. Applications, challenges, and needs for employing synthetic biology beyond the lab. Nat. Commun. 12, 1390 (2021).

3. Ceroni, F., Algar, R., Stan, G.-B. & Ellis, T. Quantifying cellular capacity identifies gene expression designs with reduced burden. Nat. Methods 12, 415–418 (2015).

4. Klumpp, S., Zhang, Z. & Hwa, T. Growth rate-dependent global effects on gene expression in bacteria. Cell 139, 1366–1375 (2009).

5. Marquez-Zavala, E. & Utrilla, J. Engineering resource allocation in artificially minimized cells: Is genome reduction the best strategy? Microb. Biotechnol. https://doi.org/10.1111/1751-7915.14233 (2023) doi:10.1111/1751-7915.14233.

6. Scott, M., Gunderson, C. W., Mateescu, E. M., Zhang, Z. & Hwa, T. Interdependence of cell growth and gene expression: origins and consequences. Science 330, 1099–1102 (2010).

7. Scott, M. & Hwa, T. Bacterial growth laws and their applications. Curr. Opin. Biotechnol. 22, 559–565 (2011).

8. Sleight, S. C., Bartley, B. A., Lieviant, J. A. & Sauro, H. M. Designing and engineering evolutionary robust genetic circuits. J. Biol. Eng. 4, 12 (2010).

9. Rugbjerg, P., Myling-Petersen, N., Porse, A., Sarup-Lytzen, K. & Sommer, M. O. A. Diverse genetic error modes constrain large-scale bio-based production. Nat. Commun. 9, 787 (2018).

10. Salis, H. M., Mirsky, E. A. & Voigt, C. A. Automated design of synthetic ribosome binding sites to control protein expression. Nat. Biotechnol. 27, 946–950 (2009).

11. Boël, G. et al. Codon influence on protein expression in E. coli correlates with mRNA levels. Nature 529, 358–363 (2016).

12. Roots, C. T., Hill, A. M., Wilke, C. O. & Barrick, J. E. Codon usage modulates the relationship between the burden and yield of protein overexpression. J. Biol. Eng. 19, 50 (2025).

13. Mitarai, N., Sneppen, K. & Pedersen, S. Ribosome collisions and translation efficiency: optimization by codon usage and mRNA destabilization. J. Mol. Biol. 382, 236–245 (2008).

14. Szavits-Nossan, J. & Ciandrini, L. Inferring efficiency of translation initiation and elongation from ribosome profiling. Nucleic Acids Res. 48, 9478–9490 (2020).

15. Subramaniam, A. R., Zid, B. M. & O’Shea, E. K. An integrated approach reveals regulatory controls on bacterial translation elongation. Cell 159, 1200–1211 (2014).

16. Nguyen, H. L. et al. Synergistic regulation of transcription and translation in Escherichia coli revealed by codirectional increases in mRNA concentration and translation efficiency. Microbiol. Spectr. 10, e0204121 (2022).

17. Tuller, T. et al. An evolutionarily conserved mechanism for controlling the efficiency of protein translation. Cell 141, 344–354 (2010).

18. Cambray, G., Guimaraes, J. C. & Arkin, A. P. Evaluation of 244,000 synthetic sequences reveals design principles to optimize translation in Escherichia coli. Nat. Biotechnol. 36, 1005–1015 (2018).

19. Farasat, I. et al. Efficient search, mapping, and optimization of multi-protein genetic systems in diverse bacteria. Mol. Syst. Biol. 10, 731 (2014).

20. Grote, A. et al. JCat: a novel tool to adapt codon usage of a target gene to its potential expression host. Nucleic Acids Res. 33, W526–31 (2005).

21. Puigbò, P., Guzmán, E., Romeu, A. & Garcia-Vallvé, S. OPTIMIZER: a web server for optimizing the codon usage of DNA sequences. Nucleic Acids Res. 35, W126–31 (2007).

22. Mauro, V. P. & Chappell, S. A. A critical analysis of codon optimization in human therapeutics. Trends Mol. Med. 20, 604–613 (2014).

23. Angov, E., Hillier, C. J., Kincaid, R. L. & Lyon, J. A. Heterologous protein expression is enhanced by harmonizing the codon usage frequencies of the target gene with those of the expression host. PLoS One 3, e2189 (2008).

24. Fallahpour, A., Gureghian, V., Filion, G. J., Lindner, A. B. & Pandi, A. CodonTransformer: a multispecies codon optimizer using context-aware neural networks. Nat. Commun. 16, 3205 (2025).

25. Borkowski, O. et al. Cell-free prediction of protein expression costs for growing cells. Nat. Commun. 9, 1457 (2018).

26. Watson, J. L. et al. De novo design of protein structure and function with RFdiffusion. Nature 620, 1089–1100 (2023).

27. Kudla, G., Murray, A. W., Tollervey, D. & Plotkin, J. B. Coding-sequence determinants of gene expression in Escherichia coli. Science 324, 255–258 (2009).

28. Welch, M. et al. Design parameters to control synthetic gene expression in Escherichia coli. PLoS One 4, e7002 (2009).

29. Nakamura, Y. Codon usage tabulated from international DNA sequence databases: status for the year 2000. Nucleic Acids Research 28, 292–292 (2000).

30. Sharp, P. M. & Li, W. H. The codon Adaptation Index--a measure of directional synonymous codon usage bias, and its potential applications. Nucleic Acids Res. 15, 1281–1295 (1987).

31. dos Reis, M., Savva, R. & Wernisch, L. Solving the riddle of codon usage preferences: a test for translational selection. Nucleic Acids Res. 32, 5036–5044 (2004).

32. Schaerli, Y., Gili, M. & Isalan, M. A split intein T7 RNA polymerase for transcriptional AND-logic. Nucleic Acids Res. 42, 12322–12328 (2014).

33. Lockless, S. W. & Muir, T. W. Traceless protein splicing utilizing evolved split inteins. Proc. Natl. Acad. Sci. U. S. A. 106, 10999–11004 (2009).

34. Zucca, S. et al. Multi-faceted characterization of a novel LuxR-repressible promoter library for Escherichia coli. PLoS One 10, e0126264 (2015).

35. Reis, A. C. & Salis, H. M. An automated model test system for systematic development and improvement of gene expression models. ACS Synth. Biol. 9, 3145–3156 (2020).

36. Goodman, D. B., Church, G. M. & Kosuri, S. Causes and effects of N-terminal codon bias in bacterial genes. Science 342, 475–479 (2013).

37. Shah, N. H., Eryilmaz, E., Cowburn, D. & Muir, T. W. Extein residues play an intimate role in the rate-limiting step of protein trans-splicing. J. Am. Chem. Soc. 135, 5839–5847 (2013).

38. Amitai, G., Callahan, B. P., Stanger, M. J., Belfort, G. & Belfort, M. Modulation of intein activity by its neighboring extein substrates. Proc. Natl. Acad. Sci. U. S. A. 106, 11005–11010 (2009).

39. Shah, N. H., Eryilmaz, E., Cowburn, D. & Muir, T. W. Naturally split inteins assemble through a “capture and collapse” mechanism. J. Am. Chem. Soc. 135, 18673–18681 (2013).

40. Kosuri, S. et al. Composability of regulatory sequences controlling transcription and translation in Escherichia coli. Proc. Natl. Acad. Sci. U. S. A. 110, 14024–14029 (2013).

41. Dong, H., Nilsson, L. & Kurland, C. G. Gratuitous overexpression of genes in Escherichia coli leads to growth inhibition and ribosome destruction. J. Bacteriol. 177, 1497–1504 (1995).

42. Ferrin, M. A. & Subramaniam, A. R. Kinetic modeling predicts a stimulatory role for ribosome collisions at elongation stall sites in bacteria. Elife 6, e23629 (2017).

43. Subramaniam, A. R., Pan, T. & Cluzel, P. Environmental perturbations lift the degeneracy of the genetic code to regulate protein levels in bacteria. Proc. Natl. Acad. Sci. U. S. A. 110, 2419–2424 (2013).

44. Suzuki, H., Brown, C. J., Forney, L. J. & Top, E. M. Comparison of correspondence analysis methods for synonymous codon usage in bacteria. DNA Res. 15, 357–365 (2008).

45. Tian, T., Li, S., Lang, P., Zhao, D. & Zeng, J. Full-length ribosome density prediction by a multiinput and multi-output model. PLoS Comput. Biol. 17, e1008842 (2021).

46. Dong, H., Nilsson, L. & Kurland, C. G. Co-variation of tRNA abundance and codon usage in Escherichia coli at different growth rates. J. Mol. Biol. 260, 649–663 (1996).

47. Schmidt, A. et al. The quantitative and condition-dependent Escherichia coli proteome. Nat. Biotechnol. 34, 104–110 (2016).

48. Verma, M. et al. A short translational ramp determines the efficiency of protein synthesis. Nat. Commun. 10, 5774 (2019).

49. MacDonald, C. T., Gibbs, J. H. & Pipkin, A. C. Kinetics of biopolymerization on nucleic acid templates. Biopolymers 6, 1–5 (1968).

50. Spitzer, F. Interaction of Markov processes. Adv. Math. (N. Y.) 5, 246–290 (1970).

51. Zia, R. K. P., Dong, J. J. & Schmittmann, B. Modeling translation in protein synthesis with TASEP: A tutorial and recent developments. J. Stat. Phys. 144, 405–428 (2011).

52. Stone, M. Cross-validatory choice and assessment of statistical predictions. J. R. Stat. Soc. Series B Stat. Methodol. 36, 111–133 (1974).

53. Batista, A. C. et al. Differentially Optimized Cell-Free Buffer Enables Robust Expression from Unprotected Linear DNA in Exonuclease-Deficient Extracts. ACS Synth. Biol. 11, 732–746 (2022).

54. Carlson, E. D., Gan, R., Hodgman, C. E. & Jewett, M. C. Cell-free protein synthesis: applications come of age. Biotechnol. Adv. 30, 1185–1194 (2012).

55. Hofmann, M., Abdo, F., Borkowski, O. & Kushwaha, M. Reconstituting alternative life using the test-bed of cell-free systems. Philos. Trans. R. Soc. Lond. B Biol. Sci. 380, 20240293 (2025).

56. Silverman, A. D., Karim, A. S. & Jewett, M. C. Cell-free gene expression: an expanded repertoire of applications. Nat. Rev. Genet. 21, 151–170 (2020).

57. Pelizzola, A. & Pretti, M. Cluster approximations for the TASEP: stationary state and dynamical transition. Eur. Phys. J. B 90, (2017).

58. Dong, J. J., Schmittmann, B. & Zia, R. K. P. Inhomogeneous exclusion processes with extended objects: the effect of defect locations. Phys. Rev. E Stat. Nonlin. Soft Matter Phys. 76, 051113 (2007).

59. Chou, T. & Lakatos, G. Clustered bottlenecks in mRNA translation and protein synthesis. Phys. Rev. Lett. 93, 198101 (2004).

60. Schlesinger, O. et al. Tuning of recombinant protein expression in Escherichia coli by manipulating transcription, translation initiation rates, and incorporation of noncanonical amino acids. ACS Synth. Biol. 6, 1076–1085 (2017).

61. Park, H. & Subramaniam, A. R. Inverted translational control of eukaryotic gene expression by ribosome collisions. PLoS Biol. 17, e3000396 (2019).

62. Bicknell, A. A. et al. Attenuating ribosome load improves protein output from mRNA by limiting translation-dependent mRNA decay. Cell Rep. 43, 114098 (2024).

63. Campbell, A. et al. The RNA helicase HrpA rescues collided ribosomes in E. coli. Mol. Cell 85, 999–1007.e7 (2025).

64. Saito, K. et al. Ribosome collisions induce mRNA cleavage and ribosome rescue in bacteria. Nature 603, 503–508 (2022).

65. Simms, C. L., Yan, L. L., Qiu, J. K. & Zaher, H. S. Ribosome collisions result in +1 frameshifting in the absence of no-go decay. Cell Rep. 28, 1679–1689.e4 (2019).

66. Dittmar, K. A., Sørensen, M. A., Elf, J., Ehrenberg, M. & Pan, T. Selective charging of tRNA isoacceptors induced by amino-acid starvation. EMBO Rep. 6, 151–157 (2005).

67. Elf, J., Nilsson, D., Tenson, T. & Ehrenberg, M. Selective charging of tRNA isoacceptors explains patterns of codon usage. Science 300, 1718–1722 (2003).

68. Bhandari, B. K. et al. Analysis of 11,430 recombinant protein production experiments reveals that protein yield is tunable by synonymous codon changes of translation initiation sites. PLoS Comput. Biol. 17, e1009461 (2021).

69. Nieuwkoop, T. et al. Revealing determinants of translation efficiency via whole-gene codon randomization and machine learning. Nucleic Acids Res. 51, 2363–2376 (2023).

70. Varenne, S. & Lazdunski, C. Effect of distribution of unfavourable codons on the maximum rate of gene expression by an heterologous organism. J. Theor. Biol. 120, 99–110 (1986).

71. Zhang, S., Goldman, E. & Zubay, G. Clustering of low usage codons and ribosome movement. J. Theor. Biol. 170, 339–354 (1994).

72. Zhang, G. & Ignatova, Z. Generic algorithm to predict the speed of translational elongation: implications for protein biogenesis. PLoS One 4, e5036 (2009).

73. Kogenaru, M. & Tans, S. J. An improved Escherichia coli strain to host gene regulatory networks involving both the AraC and LacI inducible transcription factors. J. Biol. Eng. 8, 2 (2014).

74. Jiang, Y. et al. Multigene editing in the Escherichia coli genome via the CRISPR-Cas9 system. Appl. Environ. Microbiol. 81, 2506–2514 (2015).

75. Linnet, K. & Kondratovich, M. Partly nonparametric approach for determining the limit of detection. Clin. Chem. 50, 732–740 (2004).

76. Rogers, J. K. et al. Synthetic biosensors for precise gene control and real-time monitoring of metabolites. Nucleic Acids Res. 43, 7648–7660 (2015).

77. Sabeti Azad, M. et al. Cell-Free Protein Synthesis from Exonuclease-Deficient Cellular Extracts Utilizing Linear DNA Templates. J. Vis. Exp. https://doi.org/10.3791/64236 (2022) doi:10.3791/64236.

78. Gillespie, D. T. Exact stochastic simulation of coupled chemical reactions. J. Phys. Chem. 81, 2340–2361 (1977).

79. Codon Usage Frequency Table(chart)-Genscript. https://www.genscript.com/tools/codon-frequency-table.

80. Sørensen, M. A. & Pedersen, S. Absolute in vivo translation rates of individual codons in Escherichia coli. The two glutamic acid codons GAA and GAG are translated with a threefold difference in rate. J. Mol. Biol. 222, 265–280 (1991).

81. Riba, A. et al. Protein synthesis rates and ribosome occupancies reveal determinants of translation elongation rates. Proc. Natl. Acad. Sci. U. S. A. 116, 15023–15032 (2019).

82. Steitz, J. A. Polypeptide chain initiation: nucleotide sequences of the three ribosomal binding sites in bacteriophage R17 RNA. Nature 224, 957–964 (1969).

83. Mohammad, F., Green, R. & Buskirk, A. R. A systematically-revised ribosome profiling method for bacteria reveals pauses at single-codon resolution. Elife 8, (2019).

84. Shaw, L. B., Zia, R. K. P. & Lee, K. H. Totally asymmetric exclusion process with extended objects: a model for protein synthesis. Phys. Rev. E Stat. Nonlin. Soft Matter Phys. 68, 021910 (2003).

85. Erdmann-Pham, D. D., Dao Duc, K. & Song, Y. S. The key parameters that govern translation efficiency. Cell Syst. 10, 183–192.e6 (2020).

86. Shaw, L. B., Kolomeisky, A. B. & Lee, K. H. Local inhomogeneity in asymmetric simple exclusion processes with extended objects. J. Phys. A Math. Gen. 37, 2105–2113 (2004).

87. Pearson, K. VII. Note on regression and inheritance in the case of two parents. Proc. R. Soc. Lond. 58, 240–242 (1895).

88. John Lu, Z. Q. The elements of statistical learning: Data mining, inference, and prediction. J. R. Stat. Soc. Ser. A Stat. Soc. 173, 693–694 (2010).

